# The cell cycle regulator p27^Kip1^ is responsive to proteostatic stress in adult primary neurons and promotes neuronal survival

**DOI:** 10.64898/2026.12.11.771843

**Authors:** Agata Lena Pruska, Mohamed Aziz Mahfoud, Caren Agreiter, Martin Taschler, Sofia Giurato, Sebastian Peer, Sieghart Sopper, Mariana Eca Guimaraes de Araujo, Joel S Riley, Stefano Lanzetti, Valentina di Biase, Heidelinde Jäkel, Ludger Hengst, Rüdiger Schweigreiter

**Affiliations:** Innsbruck Medical University, Biocenter, Institute of Systems Neuroscience, 6020 Innsbruck, Austria; Innsbruck Medical University, Biocenter, Institute of Medical Biochemistry, 6020 Innsbruck, Austria; Innsbruck Medical University, Department of Internal Medicine V, 6020 Innsbruck, Austria; Innsbruck Medical University, Biocenter, Institute of Cell Biology, 6020 Innsbruck, Austria; Innsbruck Medical University, Biocenter, Institute of Developmental Immunology, 6020 Innsbruck, Austria; Innsbruck Medical University, Institute of Pharmacology, 6020 Innsbruck, Austria

## Abstract

The cyclin-dependent kinase inhibitor p27^Kip1^ is a key regulator of the mammalian cell cycle and has also been shown to promote autophagy in proliferating cells. However, little is known about its function after terminal differentiation. Here, we demonstrate that p27^Kip1^ remains highly expressed in adult mouse neurons throughout advanced age. Although predominantly localized to the nucleus, a substantial fraction of p27^Kip1^ is present in the cytoplasm. In cultured primary neurons exposed to different forms of cellular stress, phosphorylation of Tyr88, a key allosteric switch of p27^Kip1^, was significantly increased following amino acid deprivation. Under these starvation conditions, p27^Kip1^ underwent a reversible redistribution from the nucleus to the cytoplasm. Moreover, genetic ablation of p27^Kip1^ in differentiated motor neuron-like NSC-34 cells impaired autophagy induction and reduced cell survival under amino acid starvation. Together, these findings identify p27^Kip1^ as an important mediator of neuronal resilience to proteostatic stress induced by impaired protein biosynthesis. Whereas p27^Kip1^-mediated autophagy is known to support the survival of proliferating cancer cells and is therefore considered detrimental from an oncological perspective, autophagy is essential for maintaining neuronal proteostasis and limiting neurodegeneration. Our findings suggest that p27^Kip1^ contributes to neuronal survival through the induction of autophagy, which may have therapeutic relevance for neurodegenerative diseases.

## INTRODUCTION

The cyclin-dependent kinase (CDK) inhibitor (CKI) p27^Kip1^ plays a fundamental role in regulating the mammalian cell cycle (Hengst et al., 1994; Polyak et al., 1994; Toyoshima & Hunter, 1994). In its canonical function as a CKI, it forms a ternary complex with cyclins and CDKs (Russo et al., 1996) controlling cell proliferation and is therefore widely recognized as a tumor suppressor. Being intrinsically disordered and lacking catalytic activity, p27^Kip1^ exerts its function by modulating CDK activity through a sequential folding-on-binding mechanism (Lacy et al., 2004), where CDK inhibition can be impaired following conformational changes that are induced by phosphorylation at three tyrosine residues within its kinase inhibitory domain (KID) (Fig. 1A) (Chu et al., 2008; Jakel et al., 2012). Phosphorylation of tyrosine 88 (Tyr88) is the primary modifying event that triggers an allosteric cascade, ultimately resulting in CDK disinhibition and converting p27^Kip1^ into an assembly factor and activator of CDKs (Chu et al., 2007; Grimmler et al., 2007; Larrea et al., 2008; Ou et al., 2012). In human cancers, mutations and reduced expression of p27^Kip1^ are common and bear significant prognostic and therapeutic implications (Chu et al., 2008).

**Figure 1.**
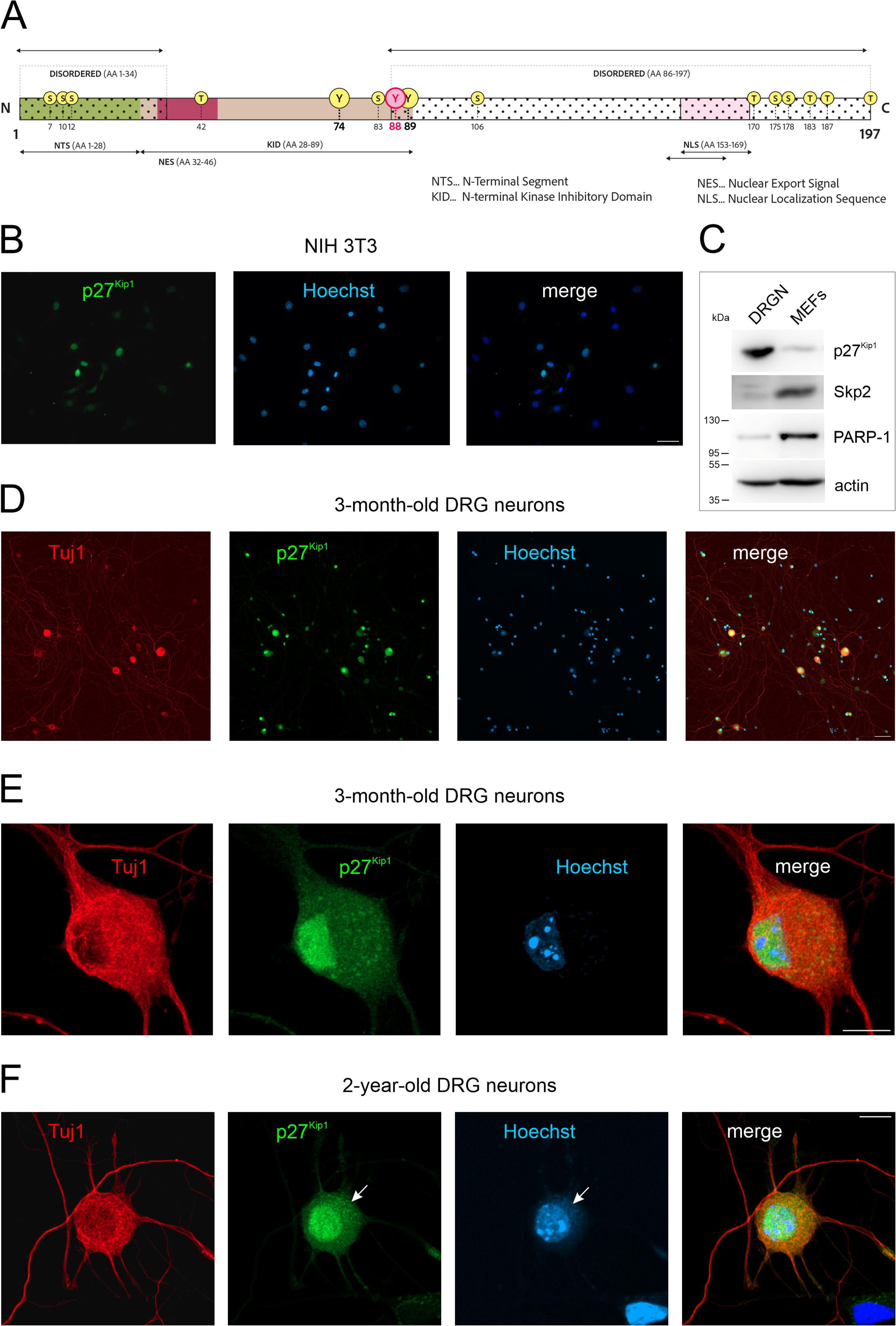
Expression of p27^Kip1^ in proliferating cells versus adult primary neurons. **(A)** Schematic representation of the primary structure of mouse p27^Kip1^, including functional annotations. Tyr88 plays a key role in the structural and functional rearrangement of the protein. **(B)** Immunostaining of p27^Kip1^ in proliferating NIH3T3 cells. Approximately one third of cells stain positive for p27^Kip1^ at a given time point. Scale bar, 50 µm. **(C)** Expression levels of cell cycle markers and PARP-1 in proliferating mouse embryonic fibroblasts (MEFs) compared with adult, postmitotic DRG neurons, as assessed by Western Blotting. **(D)** Overview of p27^Kip1^ immunostaining in a population of adult DRG neurons after 2 days in vitro (DIV). p27^Kip1^ is expressed ubiquitously in neurons. Tuj1 is a neuron-specific marker, staining class III beta-tubulin. Hoechst-positive signals lacking Tuj1 staining represent non-neuronal cells. Scale bar, 50 µm. **(E)** Close-up immunostaining of a 3-month-old DRG neuron after 2 DIV, showing p27^Kip1^ localization in both the nucleus and cytoplasm, with clear nuclear predominance. Scale bar, 10 µm. **(F)** Close-up immunostaining of a 2-year-old DRG neuron after 2 DIV. Mostly perinuclear autofluorescent lipofuscin is indicated by white arrows. Scale bar, 10 µm.

Beyond its canonical role in cell cycle regulation, p27^Kip1^ has been implicated in the control of autophagy (Chen et al., 2008; Liang et al., 2007; Nowosad et al., 2021; Nowosad et al., 2020; Short et al., 2008). Specifically, in cancer cells and proliferative cell lines exposed to nutrient starvation, p27^Kip1^ has been shown to promote autophagy by facilitating autophagic flux through binding to and stabilizing α-tubulin acetyltransferase 1 (ATAT1) (Nowosad et al., 2021). This enhances microtubule acetylation and increases the efficiency of autophagosome transport to lysosomes. In addition, p27^Kip1^ binds to LAMTOR1 at the lysosomal surface, thereby interfering with assembly of the Ragulator complex and suppressing mTORC1 activity (Nowosad et al., 2020). mTORC1 is a major endogenous inhibitor of autophagy, and its inhibition by cytoplasmic p27^Kip1^ releases this brake, allowing the transcription factor TFEB to enter the nucleus and upregulate lysosomal and autophagic genes. The cytoplasmic pool of p27^Kip1^ can help cancer cells survive adverse conditions, including chemotherapy and nutrient deprivation within the tumor microenvironment, and is therefore considered detrimental from an oncological perspective (Campos et al., 2016; Liang et al., 2007; Okuyama et al., 2021; Ziegler et al., 2021).

In adult neurons, however, autophagy serves a fundamentally different purpose. Rather than primarily mobilizing reserves to overcome periods of nutrient shortage, neuronal autophagy is essential for the clearance of dysfunctional organelles and misfolded and aggregated proteins (Sidibe et al., 2022; Stavoe & Holzbaur, 2019). The postmitotic nature of neurons precludes dilution of toxic protein aggregates through cell division. In addition, their extended architecture, with long axons and extensively branched dendrites, creates logistical barriers to protein turnover far from the soma. Finally, their high metabolic activity generates substantial oxidative and neurotransmitter-related stress that imposes a significant proteostasis burden. Despite these challenges, neurons must preserve their functional integrity throughout the organism’s lifetime, often spanning 70 to 80 years, and have therefore evolved specialized molecular adaptations to meet these demands (Bolam & Pissadaki, 2012; Kole et al., 2013; Labbadia & Morimoto, 2015; Mosharov et al., 2009; Pacelli et al., 2015; Surmeier et al., 2012).

While there is evidence supporting a critical role of p27^Kip1^ in neuronal development (Godin et al., 2012; Kawauchi et al., 2006; Nguyen et al., 2006), its function in adult mature neurons remains largely unaddressed. Evidence for a role of p27^Kip1^ in adult neurons or the adult nervous system per se is scarce and has typically focused on adult neurogenesis and its contribution to cell cycle exit in neuronal precursor cells (Andreu et al., 2015; Domingo-Muelas et al., 2023; Horster et al., 2017).

In this study, we explore the behaviour of p27^Kip1^ in adult primary neurons under conditions of proteostatic stress. Specifically, we asked whether p27^Kip1^ might serve a neuroprotective function through its ability to promote autophagy. Different from the oncological context, autophagy promotion by p27^Kip1^ in neurons would have a beneficial, protective side with possible relevance regarding the development of therapeutic strategies against neurodegenerative diseases.

## MATERIALS AND METHODS

### Cell culture

NIH 3T3 cells were cultured in high-glucose DMEM (Gibco #11960-044) supplemented with 1x L-glutamine, 1x penicillin/streptomycin, and 10% fetal bovine serum (FBS). NSC-34 cells were cultured in high-glucose DMEM supplemented with 1x L-glutamine, 1x penicillin/streptomycin, and 5% FBS. Both cell lines were maintained at 37°C, 5% CO_2_, and 95% humidity. For differentiation, NSC-34 cells were cultured for 1 week in high-glucose DMEM supplemented with 1% FBS, 1x L-glutamine, 1x penicillin/streptomycin, and 10 µM retinoic acid (Merck #R2625).

### Cell sorting

Transfected NSC-34 cells were detached with 1x PBS-EDTA and washed with 1x PBS. Single cells were sorted directly into cell culture medium in a 96-well plate using a BD FACSDiscover™ S8 equipped with the 130 µm nozzle. Scatter and imaging parameters were adjusted to gate on single cells (SSC-A / LightLoss; SSC-W / SSC-H; LightLoss W / LightLoss H; RadialMoment [SSC] / Eccentricity [SSC]). EGFP-positive cells were then gated and selected for sorting. Index sorting was enabled to record the parameters of each sorted cell.

### Primary neuron cultures

Adult (2–6-month-old) C57BL/6N mice of either sex, 5-day-old C57BL/6N pups of either sex, and 2-year-old male Mb1-Cre x Rosa26-LSL-hCD2 reporter mice were used to prepare dorsal root ganglion (DRG) neuron cultures. Dissection and dissociation of ganglia were performed as previously described (Eckharter et al., 2015). Briefly, ganglia were incubated twice at 37°C for 35 min in 0.25 mg/ml Liberase DL (Roche #05401160001) diluted in high-glucose DMEM (Gibco #11960-044), followed by incubation for 30 min in 0.05% trypsin (Gibco #15090046) diluted in calcium- and magnesium-free HBSS (Roth #9117). Ganglia were triturated in two rounds in Neurobasal-A medium (Gibco #10888-022) supplemented with B27 diluted at 1:50 (Gibco #17504044), 1x penicillin/streptomycin, and 1x L-glutamine, using a flame-polished Pasteur pipette. The pooled cell suspension was centrifuged through a DMEM-based 3.5% BSA cushion (Sigma #A7906) in a swing-out rotor at 14 × g for 15 min. The resulting cell pellet was resuspended in supplemented Neurobasal-A medium, and neurons were seeded into appropriate culture dishes or onto glass coverslips, all of which were coated with poly-L-lysine (Merck #4707) and laminin (Merck #L2020). Neurons were maintained at 37°C, 5% CO_2_, and 95% humidity. For experiments involving stress paradigms, the supplement B27 was omitted from the culture medium.

High-density hippocampal neuronal cultures were prepared from embryonic BALB/c mice of either sex at embryonic day 16.5 ± 1, as described previously (Folci et al., 2018; Kaech & Banker, 2006). Dissected hippocampi were dissociated with 2.5% trypsin, followed by mechanical trituration. Neurons were plated at high density (20,000 cells/cm²) on poly-L-lysine-coated glass coverslips. After 4 hours, the coverslips were transferred, neuron side down, into 60-mm culture dishes containing a glial feeder layer. The glial feeder layer was prepared two weeks before neuronal isolation. To prepare the feeder layer, dissected cerebral hemispheres from E16.5 ± 1 mouse embryos were incubated with 1.5% DNase for 5 minutes, followed by 2.5% trypsin for 15 min and mechanical trituration. Horse serum was used to inactivate the trypsin. Debris was removed by filtration through a 72-µm filter. The cell suspension was centrifuged at 1,000 rpm for 5 min at 4°C, and the resulting pellet was resuspended in glial medium (MEM + 0.6% glucose + 10% horse serum + 1% penicillin/streptomycin). The medium was changed 4 hours after plating and every 3-4 days thereafter until confluence. Glial cells were seeded into 60-mm cell culture dishes to establish the feeder layer.

Co-cultures of neurons and glial feeder layers were maintained in serum-free Neurobasal medium (Invitrogen #21103049) supplemented with GlutaMAX (Invitrogen #35050038) and B27 (Invitrogen #17504044) at 37°C and 5% CO_2_. Beginning at 7 days in vitro (DIV 7), the medium was partially replaced every 3–4 days by removing 1–2 mL of conditioned medium and adding an equal volume of fresh supplemented Neurobasal medium.

### Immunocytochemistry

Neurons were cultured on acid-treated glass coverslips (No. 1.5H) coated with poly-L-lysine and laminin. NIH 3T3 cells were cultured on uncoated, acid-treated glass coverslips. Neurons were prefixed in neuronal culture medium containing 4% paraformaldehyde (PFA) for 10 min. The medium was then removed, and the neurons were fixed in 4% PFA for an additional 10 min. NIH 3T3 cells were fixed in 4% PFA for 20 min without prefixation. After three washes, neurons and NIH 3T3 cells were incubated in blocking solution (3% normal goat serum, 1% BSA, 0.1% Triton^TM^ X-100, in 1x PBS; 10% normal goat serum for neurons) for 30 min, followed by incubation with the primary antibodies for 20 hours at 4°C: mouse anti-class III ß-tubulin IgG2 antibody (Tuj1 clone; BioLegend #801202; 1:750) and mouse anti-p27^Kip1^ IgG1 antibody (clone 57; BD Transduction Laboratories #610241; 1:200). After three washes with 1x PBS, secondary antibodies were added in blocking solution and incubated for 2 hours at room temperature: goat anti-mouse IgG1 Alexa Fluor™ 488 (ThermoFisher Scientific #21121) and goat anti-mouse IgG2 Alexa Fluor™ 647 (ThermoFisher Scientific #21241). Hoechst was added at a dilution of 1:5,000 during the PBS washing steps and incubated for 5 min. After a final wash with distilled water, coverslips were mounted on slides using Mowiol mounting medium. Cells were imaged with the AiryScan 2 microscope using the 405 nm laser line for Hoechst, the 488 nm line for p27^Kip1^, and the 639 nm line for Tuj1.

### Quantitation of immunostaining

Quantitative analysis of p27^Kip1^ fluorescence intensity in Tuj1-positive DRG neurons was performed using Fiji (ImageJ 1.54p). From three-channel AiryScan 2 z-stacks (Tuj1, p27^Kip1^, and Hoechst), z-slices encompassing the entire depth of individual neurons were selected to generate maximum-intensity projections (MIPs) for each channel before merging. In the green channel (p27^Kip1^), mean fluorescence intensity (MFI) was measured at 15 representative sampling points within the nucleus and at 15 points within the cytoplasm of each neuron, excluding axons. The subcellular distribution of p27^Kip1^ was expressed as the ratio of mean nuclear to mean cytoplasmic fluorescence intensity (MFI nucleus / MFI cytoplasm).

### Stress paradigms

For amino acid starvation, cells were incubated in amino acid-free DMEM/Ham’s F12 medium (US Biological #D9811-01). For control and refeeding conditions, the medium was supplemented with essential amino acids (Gibco #11130-052; diluted 1:100), non-essential amino acids (Gibco #11140-035; diluted 1:200), and L-glutamine (Merck #59202C; diluted 1:200).

For glucose/pyruvate starvation, neurons were incubated in glucose/pyruvate-free DMEM (Gibco #11966-025) supplemented with 1x penicillin/streptomycin for 33 hours.

To induce oxidative stress, hydrogen peroxide was diluted from a 30% stock solution (Merck #216763) and added directly to the supplemented Neurobasal-A culture medium to final concentrations of 70 µM or 150 µM. Neurons were incubated for 18 hours or 30 min, respectively.

For hypoxia experiments, neurons in supplemented Neurobasal-A medium were transferred to a cell culture incubator with O_2_ control (Binder CB 60 #9040-0090). The O_2_ concentration was reduced to 1% for 30 hours, while the CO_2_ concentration was maintained at 5%.

For ischemia/anoxia experiments, Neurobasal-A-based culture medium was replaced with glucose/pyruvate-free DMEM, and neurons were transferred to a hypoxia incubator chamber (STEMCELL Technologies #27310) containing 0% O_2_ and 5% CO_2_ for 6 hours. Prior to the experiment, the treatment medium had been equilibrated under anoxic conditions overnight. Neurons maintained in glucose/pyruvate-free medium under normoxic conditions and 5% CO_2_ served as controls.

### Co-immunoprecipitation and Immunoblotting

Cell lysates were prepared by lysing cultured neurons in NP-40 lysis buffer (1% NP-40, 50 mM Tris-HCl, pH 7.5, and 150 mM NaCl) supplemented with a protease inhibitor cocktail (Merck #S8820, 1:5 dilution) and phosphatase inhibitors (PhosSTOP, Roche #04906837001, 1:5 dilution). Lysates were sonicated and clarified by centrifugation at 24,000 × g for 15 min at 4°C. Protein concentrations were measured in triplicate using the DC^TM^ Protein Assay Kit (BIO-RAD #5000112), and equal total protein amounts were applied across samples. For immunoprecipitation, clarified lysates were incubated with a specific anti-pY88-p27^Kip1^ antibody covalently coupled to Protein G beads (Merck #16-266), as previously described (Jakel et al., 2011). Immunoreactive proteins were detected by immunoblotting using ECL Prime or ECL Select chemiluminescence detection reagents (Cytiva, Amersham #RPN2236 and #RPN2235, respectively) and visualized with an ImageQuant 800 imaging system (Cytiva). An HRP-conjugated mouse anti-p27^Kip1^ antibody (clone 57; BD Biosciences #624064) was used to detect p27^Kip1^ in whole-cell lysates and pY88-p27^Kip1^ immunoprecipitates. Further, Skp2 (Proteintech #15010-1-AP) and PARP-1 (Cell Signaling #9532S) antibodies were used, and the HRP-conjugated anti-actin monoclonal antibody (Proteintech #HRP-66009) served as the loading control.

### Genome editing

The CRISPR/Cas9 plasmid was designed using VectorBuilder to enable co-expression of dual guide RNAs (gRNAs), human Cas9 (hCas9), and EGFP. The gRNAs, hCas9, and EGFP were driven by U6 promoters, the CBh promoter, and the CMV promoter, respectively. Two gRNA target sites within the coding region of exon 1 of the mouse Cdkn1b gene were selected from the VectorBuilder database. gRNA1 (5’-GCTTGCCCGAGTTCTACTAC<u>AGG</u>-3’) was located at positions 767-786 of the mouse Cdkn1b gene (NM_009875.4), and gRNA2 (5’-ACCCAATTAAAGGCACCGCC<u>TGG</u>-3’) at positions 858-877. PAM motifs are underlined. Cleavage at both sites generated an 80-bp deletion, resulting in a change in the reading frame of p27^Kip1^. The vector ID was VB250214-1172vjj. Plasmid integrity was verified by sequencing before NSC-34 cells were transfected using Lipofectamine LTX (Invitrogen #A12621). EGFP-expressing cells were then isolated by single-cell sorting as described above.

### Wide-field and confocal microscopy

Wide-field imaging was performed using a DMi8 wide-field fluorescence microscope (Leica) equipped with an HC PL FLUOTAR L 40x/0.60 air objective, a SPECTRA X Light Engine (Lumencor), and a QUAD filter (Lumencor).

Confocal microscopy was performed with an LSM 980 AiryScan 2 microscope (Zeiss) equipped with an LD LCI Plan-Apochromat 25x/0.80 glycerine objective and operated in SR-4Y acquisition mode. Individual z-stacks were acquired with a frame size of 1096 x 1096 pixels, a pixel size of 0.06 µm, and a z-step size of 0.59 µm. AiryScan processing was performed.

### Kinetic profiling of cell growth and survival

Real-time live-cell imaging was performed using the Incucyte S3 Live-Cell Analysis System (Sartorius). Differentiated NSC-34 cells were cultured in poly-L-lysine-coated 24-well plates (Sarstedt). A standard scan type was selected using a 20× objective lens, and nine images per well were captured at each time point. Cell death was quantified using the fluorescent dye DiYO^TM^-3 (AAT Bioquest #17581) with fluorescence monitored in the red channel. Images were acquired automatically at 1-hour intervals over a total period of 72 hours, yielding 72 scans per experiment. Image acquisition and kinetic analysis were performed using Incucyte software (version 2024B). Mean confluence and DiYO fluorescence values were determined from the nine images acquired per well at each time point.

For Trypan Blue staining, differentiated NSC-34 cells were cultured in 12-well plates. The medium volume was adjusted to 300 µl per well. For cell harvesting, 100 µl of TrypLE™ Express (Gibco #12605-010) was added directly to each well, and the cells were detached and resuspended by pipetting. A 50-µL aliquot of the cell suspension was mixed with 50 µL of 0.4% Trypan Blue (AppliChem #23850), and 10 µL of the mixture was used for hemocytometer counting. The percentage of viable cells was calculated as follows: number of viable (shiny) cells / total number of cells (shiny and blue) X 100.

### Autophagy assay

Differentiated NSC-34 cells were cultured in poly-L-lysine-coated µ-Slide 8 wells (ibidi #80826) before amino acid depletion for 24 hours. Autophagy activity was assessed using the CYTO-ID® Autophagy Detection Kit (Enzo #ENZ-51031), according to the manufacturer’s instructions. Briefly, CYTO-ID® Green Detection Reagent and Hoechst were used at dilutions of 1:500 and 1:1,000, respectively. The 1x Assay Buffer was supplemented with 5% FBS. Cells were washed twice with 1x Assay Buffer and then incubated with the dyes for 30 min at 37°C and 5% CO_2_. Cells were washed with 1x Assay Buffer and subsequently fixed in 4% PFA for 20 min. After three washes with 1x Assay Buffer, cells were imaged using a DMi8 wide-field microscope with phase contrast and excitation at 395 nm and 470 nm for Hoechst and CYTO-ID®, respectively. Mean fluorescence intensity (MFI) in the green CYTO-ID® channel was measured in individual cells using Fiji and corrected for background.

### Statistical analysis

Statistical analyses were performed using GraphPad Prism (v11.0.0; GraphPad Software). Data were assessed for normality using the Kolmogorov–Smirnov test, and no significant deviations from a normal distribution were detected. Statistical differences were assessed using a two-way analysis of variance (ANOVA), a one-way ANOVA, or an unpaired two-tailed t-test, as indicated in the figure legends. When missing values resulted in unequal sample sizes, a mixed-effects model was applied instead of ANOVA. Pairwise comparisons were performed using Bonferroni’s or Tukey’s multiple-comparisons post hoc tests, as indicated in the figure legends. The significance threshold was set at *p* ≤ 0.05 (*p ≤ 0.05, **p ≤ 0.01, ***p ≤ 0.001, and ****p ≤ 0.0001). The figure legends indicate the exact sample sizes and how data are presented (mean ± SD; mean ± SEM). No statistical methods were used to predetermine the sample size.

## RESULTS

### p27^Kip1^ is robustly expressed in adult primary neurons up to advanced age

p27^Kip1^ has so far been closely associated with proliferating cells and tissue owing to its canonical role as a cell cycle regulator. Its second prominent function as a modulator of autophagy has likewise been investigated primarily in proliferating cells in the context of oncology. Here, we explored the distribution and expression of p27^Kip1^ in adult primary neurons, a strictly postmitotic cell type.

We first compared the expression pattern of p27^Kip1^ in proliferating cells versus neurons by immunocytochemistry. In exponentially growing cell cultures, only a minority of cells show strong nuclear p27^Kip1^ staining. Specifically, p27^Kip1^ is known to be prominently expressed during early G1 phase, whereas cells after the restriction point until mitotic exit (late G1, S, G2, and M phase) show little or no nuclear p27^Kip1^ staining, consistent with its role in regulating cell proliferation (Chu et al., 2008; Hengst & Reed, 1996; Perucca et al., 2009). We examined unsynchronized, proliferating NIH 3T3 cells and found approximately one third of the cells to be p27^Kip1^-positive (Fig. 1B), consistent with previously published data (Perucca et al., 2009).

We next stained cultured primary neurons obtained from dorsal root ganglia (DRG) of adult wild-type mice for p27^Kip1^. All healthy neurons were immunopositive for p27^Kip1^ (Fig. 1D). Interestingly, relative to the nuclear signal, the cytoplasmic p27^Kip1^ signal was more prominent in neurons than in proliferating NIH 3T3 cells. p27^Kip1^ localization was largely confined to the soma, with only faint signals detected in axons (Fig. 1D-E).

While these neurons were obtained from young adult animals (approximately 3 months old), we asked whether this expression pattern changed with advanced age. DRG neurons from 2-year-old mice showed no apparent change in p27^Kip1^ expression or subcellular distribution (Fig. 1F).

We then directly compared p27^Kip1^ expression levels in adult neurons with those in immortalized, proliferating mouse embryonic fibroblasts (MEFs). p27^Kip1^ levels were markedly higher in neurons than in MEFs (Fig. 1C). In contrast, Skp2, a component of the SCF-Skp2 ubiquitin ligase complex that targets p27^Kip1^ for proteolytic degradation (Chu et al., 2008), was expressed at higher levels in MEFs than in neurons. A similar pattern was observed for poly (ADP-ribose) polymerase 1 (PARP-1), an enzyme involved in DNA damage repair and DNA replication (Ray Chaudhuri & Nussenzweig, 2017). Thus, the molecular signature associated with actively proliferating cells was inverted in adult postmitotic neurons. Importantly, p27^Kip1^ and its natural antagonist, Skp2, showed opposing expression patterns, consistent with the high p27^Kip1^ levels observed in neurons.

Together, these experiments demonstrate that p27^Kip1^ is robustly expressed in adult primary neurons and remains highly expressed into advanced age. The protein localizes to both the nucleus and cytoplasm, with a clear predominance of the nuclear pool.

### Tyr88 phosphorylation in p27^Kip1^ is selectively upregulated under amino acid starvation

Based on the established link between p27^Kip1^ and autophagy induction (Chen et al., 2008; Liang et al., 2007; McKay & White, 2021; Nowosad et al., 2021; Nowosad et al., 2020; Short et al., 2008), we hypothesized that p27^Kip1^ might contribute to stress resilience in postmitotic neurons. We reasoned that if p27^Kip1^ responds to forms of cellular stress, this response might be reflected in its Tyr88 phosphorylation status, a key conformational switch in the protein; phosphorylation of Tyr88 induces a profound conformational change that triggers a series of subsequent phosphorylation events, resulting in structural, functional, and spatial rearrangement of the protein (Chu et al., 2007; Grimmler et al., 2007; Larrea et al., 2008; Ou et al., 2012; Rath & Senapati, 2016). To investigate this, we subjected adult primary neurons to different cellular stress paradigms and monitored phosphorylation of Tyr88.

We first subjected adult DRG neurons to amino acid or glucose deprivation and immunoprecipitated phospho-Tyr88-p27^Kip1^ (pY88-p27^Kip1^) using a phosphospecific p27^Kip1^ antibody. Amino acid deprivation has previously been shown to increase the colocalization of p27^Kip1^ with lysosomal compartments in proliferating cell lines and to be associated with upregulation of autophagy (Nowosad et al., 2020). Depriving neurons of amino acids for 33–40 hours resulted in a significant increase in pY88 levels (Fig. 2A). Refeeding with amino acids at basal concentrations for 5 hours partially restored pY88 levels to those of control neurons. In contrast, deprivation of glucose and pyruvate had no effect on pY88 levels (Fig. 2B).

**Figure 2.**
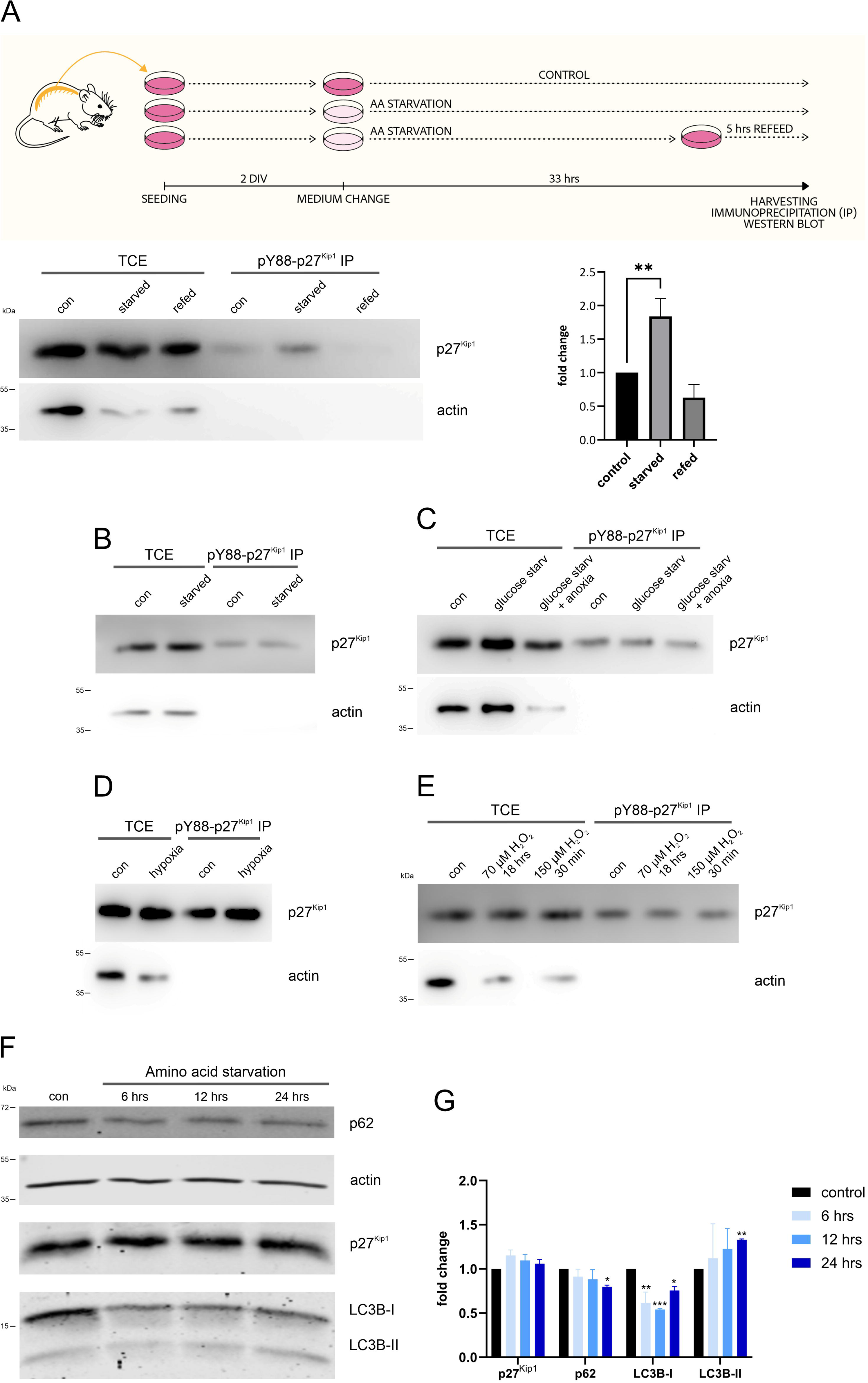
Regulation of Tyr88 phosphorylation under different stress paradigms. **(A)** Schematic depiction of the amino acid (aa) starvation paradigm in adult DRG neurons. Immunoblot analysis of p27^Kip1^ in total cell extracts (TCE) and of pY88-p27^Kip1^ following immunoprecipitation (IP) under basal conditions (control), after 33 hours of amino acid starvation, and after 5 hours of refeeding with amino acids. Densitometric quantification of pY88-p27^Kip1^ levels normalized to total p27^Kip1^ in the TCE and to the control condition. Three independent experiments were analyzed for each condition; data are presented as mean ± SD. Statistical significance was determined by one-way ANOVA, followed by Bonferroni’s multiple-comparisons post hoc test for pairwise comparisons. p-values are indicated for p ≤ 0.05. **(B)** Immunoblot analysis of p27^Kip1^ in TCE and of pY88-p27^Kip1^ following IP under basal conditions (control) and after 33 hours of glucose/pyruvate deprivation. **(C)** Immunoblot analysis of p27^Kip1^ in TCE and of pY88-p27^Kip1^ following IP under basal conditions (control) and after glucose/pyruvate withdrawal under normoxic conditions or anoxia (0% O_2_) for 6 hours. **(D)** Immunoblot analysis of p27^Kip1^ in TCE and of pY88-p27^Kip1^ following IP under basal conditions (control) and after exposure of neurons to hypoxia (1% O_2_) for 30 hours. **(E)** Immunoblot analysis of p27^Kip1^ in TCE and of pY88-p27^Kip1^ following IP under basal conditions (control) and after exposure of neurons to two different concentrations of H_2_O_2_ for the time intervals indicated. At least two independent experiments were carried out for panels B-E. **(F)** Immunoblot analysis of autophagy markers, p27^Kip1^, and actin in total cell extracts from cultured adult DRG neurons over a 24-hour time course of amino acid starvation, with amino acid-replete control conditions. **(G)** Densitometric quantification of the same antigens, normalized to the respective signal in the control condition. Three independent experiments were carried out, and data are presented as mean ± SD. Statistical significance was determined by one-way ANOVA for each antigen, followed by Bonferroni’s multiple-comparisons post hoc test for pairwise comparisons with the control. p-values are indicated for p ≤ 0.05. DIV, days in vitro; TCE, total cell extract; IP, immunoprecipitation.

Because neurons are highly dependent on a constant oxygen supply, we next exposed adult DRG neurons to hypoxia (1 vol% O_2_) for 30 hours (Fig. 2D) or to anoxia (0 vol% O_2_) in glucose-free medium (to prevent induction of anaerobic glycolysis) for 6 hours (Fig. 2C). Neither condition resulted in altered Tyr88 phosphorylation. We finally subjected neurons to oxidative stress, the opposite of hypoxic or anoxic stress, by incubating them with two different concentrations of H_2_O_2_ for different time intervals. Again, Tyr88 phosphorylation was not changed under either condition (Fig. 2E). We observed that during extended starvation, actin levels became unstable, whereas total p27^Kip1^ levels remained unchanged. By measuring protein concentration, we ensured equal total protein amounts across samples.

Together, these experiments revealed a selective and reversible increase in Tyr88 phosphorylation of p27^Kip1^ during amino acid starvation, but not in response to other forms of cellular stress tested, including glucose and oxygen deprivation, or oxidative stress. Importantly, total p27^Kip1^ levels remained unchanged under amino acid starvation (Fig. 2A), indicating that the increase in pY88 reflects altered phosphorylation rather than increased p27^Kip1^ synthesis.

To further characterize the response of primary neurons to amino acid starvation, we monitored the autophagy markers p62 and LC3B over a 24-hour time course (Fig. 2F and G). Amino acid deprivation resulted in a rapid decrease of p62 and LC3B-I within 6 hours, whereas LC3B-II levels showed a sustained increase throughout the observation period. This pattern is consistent with induction of autophagy and indicates that upregulation of Tyr88 phosphorylation occurs in the context of starvation-induced autophagic activity (Yoshii & Mizushima, 2017).

### A reversible nucleo-cytoplasmic shift of p27^Kip1^ induced by amino acid starvation in adult peripheral and central neurons independently of age

Having established a biochemical response of p27^Kip1^ to amino acid starvation, we next investigated whether this stress condition also affects its subcellular distribution. We subjected adult DRG neurons to amino acid starvation and quantified the subcellular distribution of p27^Kip1^ by immunocytochemistry. Under basal conditions, p27^Kip1^ was predominantly localized to the nucleus.

Following 48 hours of amino acid starvation, however, p27^Kip1^ showed a marked redistribution from the nucleus to the cytoplasm (Fig. 3A). This shift was reversible, as refeeding with amino acids for 9 hours partially restored the predominantly nuclear localization of p27^Kip1^.

**Figure 3.**
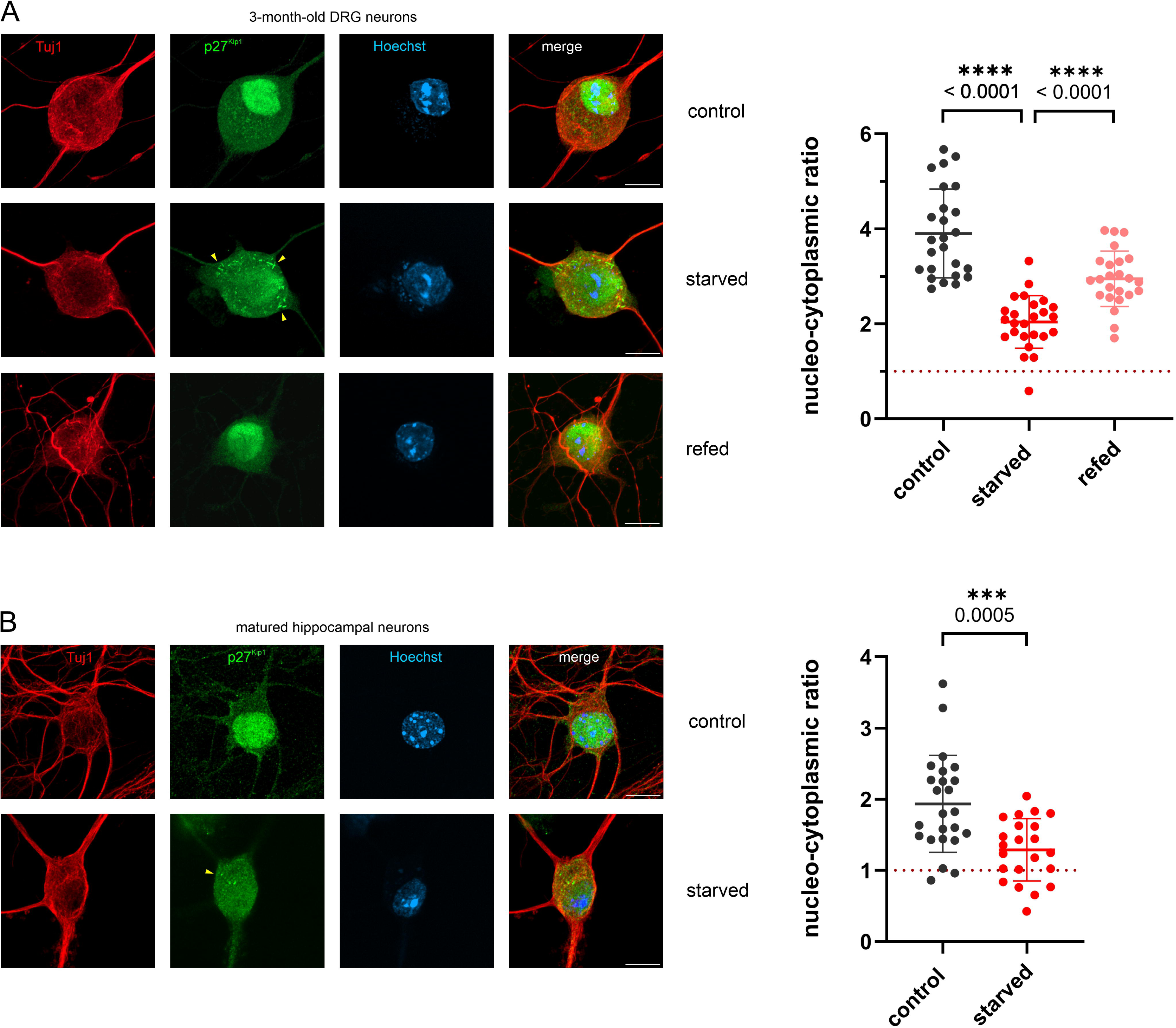
Nucleo-cytoplasmic redistribution of p27^Kip1^ under amino acid starvation in central and peripheral neurons. **(A)** After 2 DIV, adult DRG neurons were subjected to amino acid starvation for 48 hours and then refed with amino acids for 9 hours. The nucleo-cytoplasmic ratio of p27^Kip1^ was determined in individual neurons by quantitative immunocytochemistry. A nucleo-cytoplasmic ratio of 1.00 indicates equal distribution between nucleus and cytoplasm (dotted line). In starved neurons, elongated p27^Kip1^-immunopositive aggregates are formed; these are not observed after refeeding (yellow arrowheads). Statistical significance was determined by one-way ANOVA, followed by Bonferroni’s multiple-comparisons post hoc test for pairwise comparisons. Scale bar, 10 µm. **(B)** Embryonic hippocampal neurons were matured in an astrocyte coculture for three weeks before being subjected to L-glutamine deprivation for 1 week. The nucleo-cytoplasmic ratio of p27^Kip1^ was determined by quantitative immunocytochemistry. A nucleo-cytoplasmic ratio of 1.00 indicates equal distribution between nucleus and cytoplasm (dotted line). In contrast to DRG neurons, only a few p27^Kip1^-immunopositive aggregates are observed in starved neurons (yellow arrowhead). Statistical significance was determined by an unpaired two-tailed t-test. Scale bar, 10 µm. For each condition, 25 neurons from two independent experiments were analyzed, and data are presented as mean ± SD. Each data point represents one neuron. p-values are indicated for p ≤ 0.05.

DRG neurons are peripheral neurons and may not fully represent the behavior of central neurons. We therefore asked whether p27^Kip1^ also responds to metabolic stress in neurons of the central nervous system (CNS). To this end, we analyzed mouse embryonic hippocampal neurons maintained in culture for 3 weeks, a time point at which these neurons are considered to exhibit mature characteristics (Kaech & Banker, 2006; van Spronsen et al., 2013). Because hippocampal neurons are cultured together with astrocytes, which can provide metabolic support, we deprived the co-culture of L-glutamine for an extended period of 1 week. Under these conditions, p27^Kip1^ showed a pronounced redistribution from the nucleus to the cytoplasm (Fig. 3B), similar to that observed in adult DRG neurons subjected to complete amino acid starvation (Fig. 3A).

Since p27^Kip1^ was expressed at high levels in neurons at advanced age (Fig. 1C), we wondered whether the response of p27^Kip1^ to amino acid starvation would be maintained at advanced age. We therefore compared DRG neurons obtained from 5-day-old and 2-year-old mice. As shown in Figure 4A and B, amino acid starvation induced a significant and reversible nucleo-cytoplasmic shift of p27^Kip1^ in both age groups. Autofluorescent lipofuscin was abundant in the cytoplasm of neurons from 2-year-old mice (Fig. 4B), partially masking the difference in the nuclear versus cytoplasmic distribution of p27^Kip1^ compared with neurons from younger mice (Fig. 3A and 4A). The responsiveness of p27^Kip1^, however, was preserved at advanced age.

**Figure 4.**
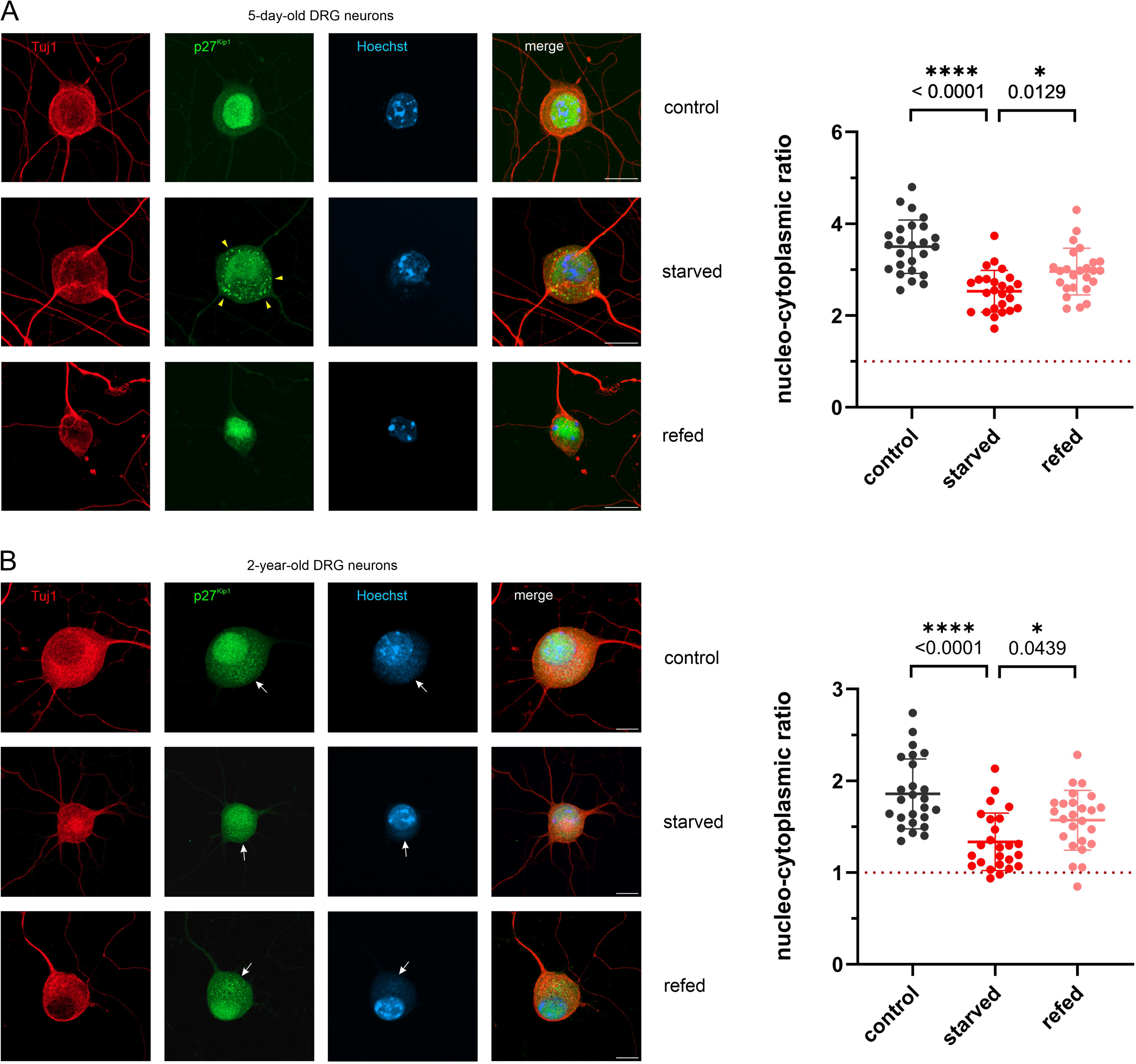
p27^Kip1^ shifts from the nucleus to the cytoplasm independently of age. **(A)** DRG neurons isolated from 5-day-old pups were subjected to amino acid starvation for 48 hours after 2 DIV and then refed with amino acids for 5 hours. The nucleo-cytoplasmic ratio of p27^Kip1^ was determined in individual neurons by quantitative immunocytochemistry. A nucleo-cytoplasmic ratio of 1.00 indicates equal distribution between nucleus and cytoplasm (dotted line). As in neurons from adult mice, elongated p27^Kip1^-immunopositive aggregates are formed in starved neurons (yellow arrowheads). Scale bar, 10 µm. **(B)** DRG neurons prepared from 2-year-old mice were subjected to amino acid starvation for 48 hours after 2 DIV and then refed with amino acids for 5 hours. The nucleo-cytoplasmic ratio of p27^Kip1^ was determined by quantitative immunocytochemistry. A nucleo-cytoplasmic ratio of 1.00 indicates equal distribution between nucleus and cytoplasm (dotted line). Autofluorescent lipofuscin is observed in all neurons, primarily in a perinuclear pattern, independently of starvation status (white arrows). In contrast to neurons from young mice, no marked p27^Kip1^-immunopositive aggregates are observed in starved neurons. Scale bar, 10 µm. For each condition, 25 neurons from two independent experiments were analyzed, and data are presented as mean ± SD. Each data point represents one neuron. Statistical significance was determined by one-way ANOVA, followed by Bonferroni’s multiple-comparisons post hoc test for pairwise comparisons. p-values are indicated for p ≤ 0.05.

Together, these findings demonstrate that p27^Kip1^ undergoes a robust and reversible redistribution from the nucleus to the cytoplasm in response to amino acid starvation in both peripheral and central neurons. This response was maintained throughout different stages of neuronal aging.

### Genetic ablation of p27^Kip1^ results in impaired autophagy and diminished survival under amino acid starvation

To investigate the role of p27^Kip1^ in neurons in more detail, we generated a p27^Kip1^ knockout by CRISPR/Cas-9-mediated genome editing in NSC-34 cells. NSC-34 is a motor neuron-like hybrid cell line created by fusion of embryonic mouse motor neurons with mouse neuroblastoma cells (Cashman et al., 1992). Genomic editing deleted most of the disordered C-terminal region of p27^Kip1^ (amino acids 89–197), leaving the N-terminal region fused to a short peptide of altered reading frame with a premature stop codon, thereby fulfilling the major criteria of nonsense-mediated mRNA decay (NMD; Fig. 5A) (Lindeboom et al., 2016; Tan et al., 2022). We sorted single transfected cells and characterized two knockout clones, I and II, by immunoblotting using an antibody recognizing an epitope within the KID of p27^Kip1^ (amino acids 57–68) (Bjorklund et al., 2010). Both clones were homozygous for a knockout allele, as verified by sequencing (data not shown), and lacked detectable p27^Kip1^-related signal (Fig. 5B). Both clones were used throughout this study.

**Figure 5.**
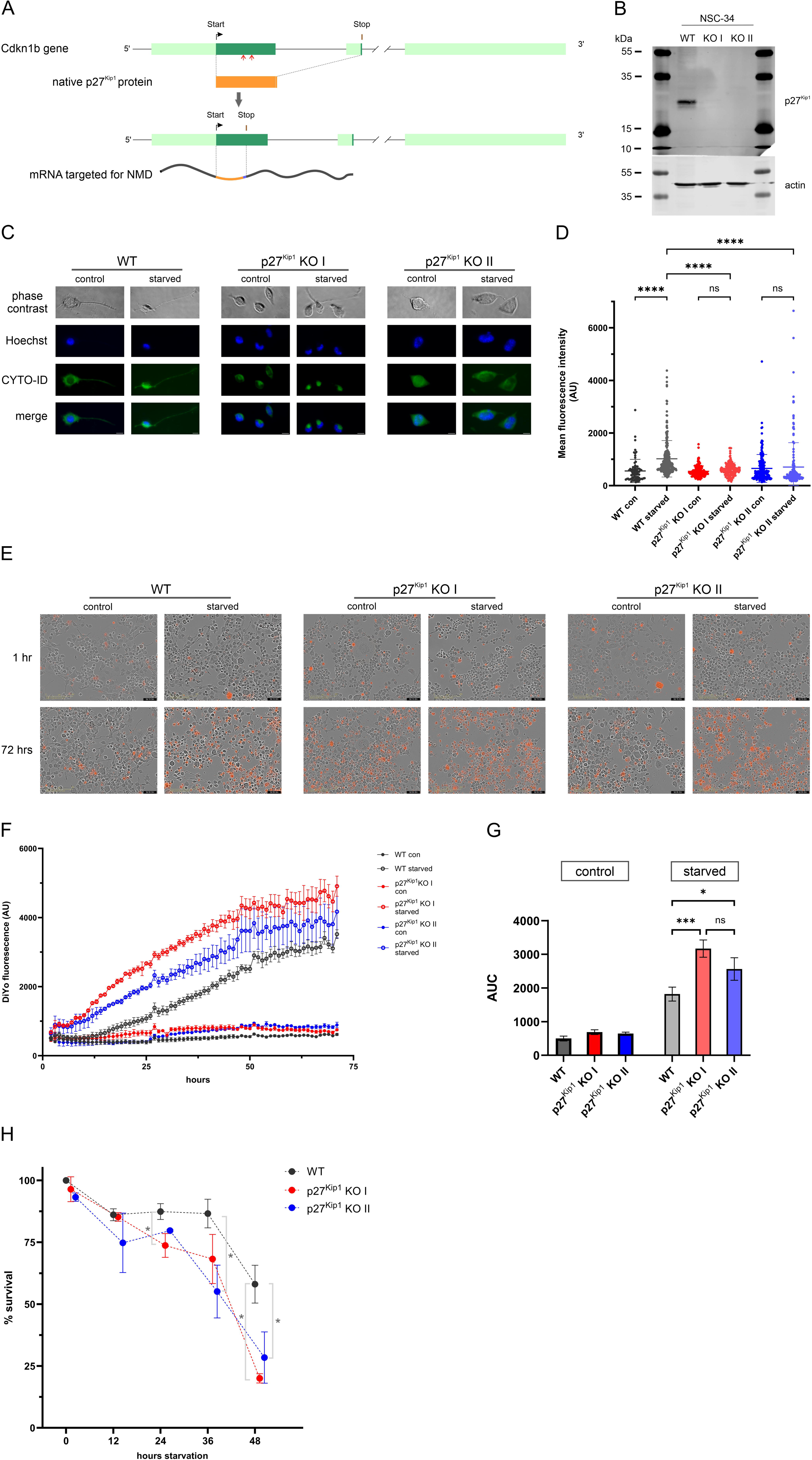
Genetic ablation of p27^Kip1^ results in reduced autophagic activity and diminished survival under metabolic stress. **(A)** Genetic deletion strategy for p27^Kip1^ in NSC-34 cells through CRISPR/Cas9-mediated genomic editing. The Cdkn1b gene, encoding the p27^Kip1^ protein, is shown to scale, with exons in light green and the coding sequence in dark green. Two cleavage sites (red arrows) in exon 1 were targeted to delete a fragment of the coding sequence and induce a frameshift, thereby generating a premature stop codon. The resulting mRNA (original sequence in yellow, novel sequence with premature stop codon in blue) was predisposed to nonsense-mediated decay. **(B)** Western Blot analysis of p27^Kip1^ expression in wild-type NSC-34 cells and the two p27^Kip1^ knockout clones, I and II. p27^Kip1^ was detected with the clone 57 anti-p27^Kip1^ antibody. No p27^Kip1^-related signal was detected in either knockout clone. Actin served as a loading control. **(C)** Wide-field images of wild-type NSC-34 cells and two p27^Kip1^ knockout clones, I and II; cells were subjected to amino acid starvation for 24 hours before incubation with the fluorogenic CYTO-ID® autophagy probe and Hoechst. **(D)** Mean fluorescence intensity (MFI) was determined in individual cells and plotted for each genotype and condition. Upon starvation, autophagy-associated fluorescence rose significantly in wild-type cells but not in either knockout clone. Each data point represents one cell. Between 150 and 200 cells were analyzed per group; data are presented as mean ± SD. Statistical significance was determined by two-way ANOVA, followed by Tukey’s multiple-comparisons post hoc test for pairwise comparisons. **(E)** Wide-field Incucyte images from a 72-hour time course of differentiated wild-type NSC-34 cells and the two p27^Kip1^ knockout clones I and II. Amino acid starvation was initiated at time point 0. The fluorogenic probe DiYO was added to each well at the start of the experiment. Phase contrast images merged with the red DiYO channel are shown. Scale bar, 200 µm. **(F)** DiYO fluorescence curves for each genotype and condition over a 72-hour time span, with images acquired at 1-hour intervals. DiYO fluorescence was normalized to the respective confluence. Each data point represents the mean of three independent experiments; data are presented as mean ± SEM. **(G)** The area under each DiYO fluorescence curve (AUC) was calculated, and data are presented as mean ± SD. Statistical significance was determined by two-way ANOVA, followed by Tukey’s multiple-comparisons post hoc test for pairwise comparisons. DiYO fluorescence was significantly increased between wild-type cells and both p27^Kip1^ knockout clones, indicating more cell death in the p27^Kip1^ knockout. **(H)** Survival of differentiated NSC-34 cells under amino acid starvation was assessed by Trypan Blue staining. Survival was significantly lower in both p27^Kip1^ knockout clones (I and II) than in wild-type NSC-34 cells. Measurements for each condition were performed in triplicate, and two independent experiments were carried out. Data are presented as mean ± SD. Statistical significance was assessed by two-way ANOVA, followed by Tukey’s multiple-comparisons post hoc test for pairwise comparisons. p-values are indicated for p ≤ 0.05. NMD, nonsense-mediated mRNA decay.

Because our study focuses on the role of p27^Kip1^ in non-proliferative, postmitotic neuronal cells, we differentiated NSC-34 cells by serum reduction and treatment with retinoic acid (RA). After one week of differentiation, we measured the kinetic growth profile of the cells by Incucyte live-cell imaging, which confirmed the non-proliferative state of both wild-type and p27^Kip1^ knockout cells (Suppl. Fig. 1). We next asked whether p27^Kip1^ is required for the induction of autophagy under amino acid starvation in non-proliferative cells, as has been described previously with proliferating cell lines (Nowosad et al., 2020). We therefore subjected differentiated NSC-34 cells to amino acid deprivation and quantified autophagic vesicles using CYTO-ID®, a fluorogenic dye that preferentially labels autophagolysosomes (Chan et al., 2012; Guo et al., 2015). Whereas wild-type cells showed a highly significant increase in autophagic fluorescence after 24 hours of amino acid deprivation, neither p27^Kip1^ knockout clone exhibited an increase in autophagy (Fig. 5C and D). Starvation-induced autophagic fluorescence was significantly lower in p27^Kip1^ knockout cells than in wild-type cells, indicating that loss of p27^Kip1^ impairs the ability of differentiated NSC-34 cells to increase autophagy under nutrient starvation.

We then asked whether impaired autophagy in the absence of p27^Kip1^ is associated with reduced cell survival under the same starvation conditions. Differentiated wild-type and knockout NSC-34 cells were subjected to amino acid withdrawal and analyzed by Incucyte using DiYO, a cell-impermeant fluorogenic dye that labels nuclear DNA selectively in dead or dying cells (Becker et al., 1994). As shown in Figure 5E-G, p27^Kip1^ knockout cells exhibited significantly reduced survival compared with wild-type cells. We further assessed cell viability under starvation conditions using Trypan blue staining. Consistent with the DiYO assay, p27^Kip1^ knockout cells showed significantly reduced viability compared with wild-type cells (Fig. 5H).

Together, these findings demonstrate that loss of p27^Kip1^ in differentiated, non-proliferating NSC-34 cells impairs the induction of autophagy and is associated with reduced survival under amino acid deprivation. These data support an important role for p27^Kip1^ in strengthening resilience to proteostatic stress in differentiated neuronal cells, consistent with its autophagy-promoting function.

## DISCUSSION

Biological function depends on the precise spatiotemporal distribution of proteins within cells. Controlled multilocalization of a protein to different cellular compartments can confer multifunctionality, a phenomenon that has become known as moonlighting (Sigaeva et al., 2026; Singh & Bhalla, 2020). The prevalence of moonlighting is likely substantially underestimated and may become increasingly apparent with systematic large-scale analyses of proteins at the subcellular level.

p27^Kip1^ is emerging as a prototypical moonlighting protein. While nuclear-localized p27^Kip1^ has been primarily involved in cell cycle regulation, cytoplasmic p27^Kip1^ has been implicated in autophagy. This does not exclude additional functionalities, and it is currently indeed unknown what the function of nuclear-localized p27^Kip1^ might be in adult postmitotic neurons, decades after exiting the cell cycle.

Our study adds to the characterization of p27^Kip1^ moonlighting in two respects. First, we investigated p27^Kip1^ behavior and function in terminally differentiated cells, a cellular context that has received little attention so far. Most studies of both the canonical cell cycle-related function and the non-canonical role in autophagy promotion have been performed with proliferating cells. Second, we directly visualized the intercompartmental shift of p27^Kip1^ between the nucleus and cytoplasm in adult neurons by imaging. Such redistribution is more difficult to observe in proliferating cells because only a small subset of cells expresses nuclear p27^Kip1^ at any given time. For this reason, nucleo-cytoplasmic redistribution of p27^Kip1^ in proliferating cells has typically been assessed by subcellular fractionation (Short et al., 2008) or inferred from its interaction with lysosomal proteins, including LAMP2 and LAMTOR1 (Nowosad 2020). Adult neurons may therefore provide a useful model system for investigating the molecular mechanisms underlying the regulated redistribution of p27^Kip1^ using direct, imaging-based techniques.

A lot of molecular information has been gathered on the post-translational regulation of p27^Kip1^. Subcellular localization, stability, and function of p27^Kip1^ are tightly regulated by a complex network of phosphorylations (Chu et al., 2008). In proliferating cells, phosphorylation of Tyr88 represents a key molecular switch because it controls the CDK-inhibitory activity and stability of p27^Kip1^ (Chu et al., 2007; Grimmler et al., 2007; Larrea et al., 2008; Ou et al., 2012; Rath & Senapati, 2016). In its unphosphorylated state, nuclear p27^Kip1^ binds tightly to its canonical binding partners, cyclins and CDKs, forming a stable ternary complex that efficiently inhibits CDK activity. Phosphorylation of Tyr88 triggers a specific conformational change that ejects a 3_10_ helix from the ATP-binding pocket of the CDK, leading to reactivation of the kinase and subsequent phosphorylation of p27^Kip1^ by the bound CDK. This phosphorylation enables recognition of p27^Kip1^ by the SCF–Skp2 ubiquitin ligase complex, thereby targeting p27^Kip1^ for proteasomal degradation. Although the role of Tyr88 phosphorylation in regulating protein–protein interactions has been characterized primarily in the context of cyclin–CDK complexes, it is noteworthy that p27^Kip1^ binds directly to the nuclear p130/E2F4 transcriptional repressor complex and appears to regulate its activity by recruiting cyclins and CDKs (Bachs et al., 2018; Orlando et al., 2015; Pippa et al., 2012). It is therefore conceivable that Tyr88 phosphorylation is also involved in the regulation of the p130/E2F4 repressor complex, potentially providing a mechanistic link to the function of nuclear p27^Kip1^ in adult postmitotic neurons. Indeed, p130 and E2F4 are the predominant members of the pocket protein and E2F families, respectively, in adult neurons and play a crucial role in maintaining the transcriptional silencing of cell cycle and pro-apoptotic genes (Iyirhiaro et al., 2014; Liu et al., 2005).

The increase in Tyr88 phosphorylation that we observed after extended periods of starvation is indicative of a relatively late phosphorylation event that may occur in the cytoplasm. The tyrosine kinases known to phosphorylate Tyr88 are not restricted to the nucleus but comprise receptor tyrosine kinases as well as cytoplasmic and nucleo-cytoplasmic kinases, including members of the Src family, JAK2, and c-Abl (Jakel et al., 2012). Future studies will be required to characterize the phospho-signature of neuronal p27^Kip1^ under basal and starvation conditions and to determine whether Tyr88 phosphorylation plays a role in the starvation response or in any other p27^Kip1^-mediated processes in postmitotic neurons.

While nutrient starvation — a form of proteostatic stress — is of immediate relevance for studying the autophagy-related function of p27^Kip1^ in the context of oncology because it mimics nutrient deprivation in the tumor microenvironment, the context is different for neurons. Even under physiological conditions, neurons face exceptional proteostatic challenges due to their longevity, structural complexity, and high metabolic activity, all of which contribute to organelle damage and the accumulation of misfolded and aggregated proteins (Bolam & Pissadaki, 2012; Kole et al., 2013; Labbadia & Morimoto, 2015; Surmeier et al., 2012). Cellular degradative pathways, particularly the ubiquitin-proteasome system and the autophagy-lysosomal pathway, play critical roles throughout a neuron’s lifetime in clearing damaged cellular components and keeping protein aggregation in check (Mallucci et al., 2020; Sidibe et al., 2022; Stavoe & Holzbaur, 2019).

Proteostatic stress is further exacerbated with the onset of neurodegenerative disease. Due to genetic susceptibility or external stressors, proteostasis becomes progressively compromised, which is reflected in the build-up of intracellular or extracellular protein aggregates. Cellular degradative pathways are engaged to cope with this burden but eventually become overwhelmed by accumulating misfolded and aggregating proteins, ultimately resulting in metabolic failure and cell death (Nixon & Rubinsztein, 2024). Several neurodegenerative diseases are associated with mutations in genes involved in autophagy, suggesting a causal link between autophagy failure and neurodegeneration. For instance, mutations in PINK1, Parkin, LRRK2, and DJ-1 have been identified in familial Parkinson’s disease, and all four proteins have been implicated in pathways regulating mitophagy, the autophagic degradation of aged and damaged mitochondria (Li et al., 2023). Furthermore, mutations in C9ORF72 are a major genetic cause of familial amyotrophic lateral sclerosis (ALS). C9ORF72 has been linked to autophagosome biogenesis, and loss of C9ORF72 impairs autophagy in primary neurons and synergizes with the ALS-linked protein Ataxin-2 to cause lower motor neuron degeneration, suggesting that impaired autophagy may contribute to ALS pathogenesis (Sellier et al., 2016; Webster et al., 2016).

Together, these studies underscore the critical role of autophagy in maintaining neuronal proteostasis and the role of autophagy failure in the pathogenesis of neurodegenerative diseases. It will therefore be important to determine whether p27^Kip1^ is similarly regulated under disease-associated stress conditions and whether its autophagy-promoting function contributes to neuronal preservation in vivo.

## CONCLUSION

Neurons are persistently exposed to stressors and noxious agents throughout their decades-long lifetime without the possibility of replacement. For this reason, they have evolved a plethora of molecular mechanisms to mitigate their vulnerability and enhance stress resilience. We show in this study that the canonical cell cycle regulator p27^Kip1^ contributes to neuronal stress resilience. We demonstrate that p27^Kip1^ is expressed at high levels in adult neurons into advanced age and responds selectively to proteostatic stress triggered by amino acid starvation through phosphomodulation of a key Tyr residue and redistribution from the nucleus to the cytoplasm. Genetic ablation of p27^Kip1^ in neuron-like cells results in impaired starvation-induced autophagy and diminished survival under conditions of proteostatic stress. The autophagy-related function of p27^Kip1^, particularly its cytoplasmic pool, may therefore represent an endogenous stress-response mechanism in adult neurons. In contrast to its role in cancer cells, the autophagy-promoting function of p27^Kip1^ is potentially beneficial from a clinical perspective with therapeutic relevance for neurodegenerative diseases.

## ACKNOWLEDGEMENTS

We thank Johanna Gostner for sharing retinoic acid with us. We further thank Stephanie zur Nedden and Motahareh Safari Solina for giving us access to hypoxia and ischemia cell culture equipment. We are indebted to William J. Olson for providing 2-year-old Mb1-Cre x Rosa26-LSL-hCD2 reporter mice. Markus Hartl is acknowledged for advice on the CRISPR/Cas-9 strategy, and Martin Offterdinger for providing expertise on confocal imaging and image processing.

## AUTHOR CONTRIBUTIONS

A.L.P. performed experiments and analyzed data. M.A.M. performed experiments and analyzed data.

C.A. performed experiments. M.T. performed experiments. S.G. analyzed data. S.P. and S.S. carried out FACS. M.E.G.A. contributed to autophagy experiments. J.S.R. contributed to Incucyte experiments. S.L. and V.D.B. provided hippocampal neuron cultures. H.J. designed experiments, validated data, and provided supervision. L.H. secured funding, designed experiments, and critically reviewed the manuscript. R.S. conceived the study, designed experiments, secured funding, provided supervision, analyzed data, prepared the figures, and wrote the manuscript. All authors have read and agreed to the final version of the manuscript.

## DATA AVAILABILITY

All data are available from the authors upon request.

---

**Supplementary Figure 1 (A)** Wide-field phase contrast Incucyte images from a 30-hour time course of differentiated wild-type NSC-34 cells and the two p27^Kip1^ knockout clones I and II, monitoring confluence. The confluence mask was generated by the Incucyte software. Confluence remained stable after differentiation, consistent with a postmitotic state. **(B)** Confluence curves for each genotype over a 30-hour time span, with images acquired at 1-hour intervals. Each data point represents the mean of two independent experiments and is presented as mean ± SEM.

