## Supplementary figures and images for "The cell cycle regulator p27^Kip1^ is responsive to proteostatic stress in adult primary neurons and promotes neuronal survival"

### Supplemental Figure 1

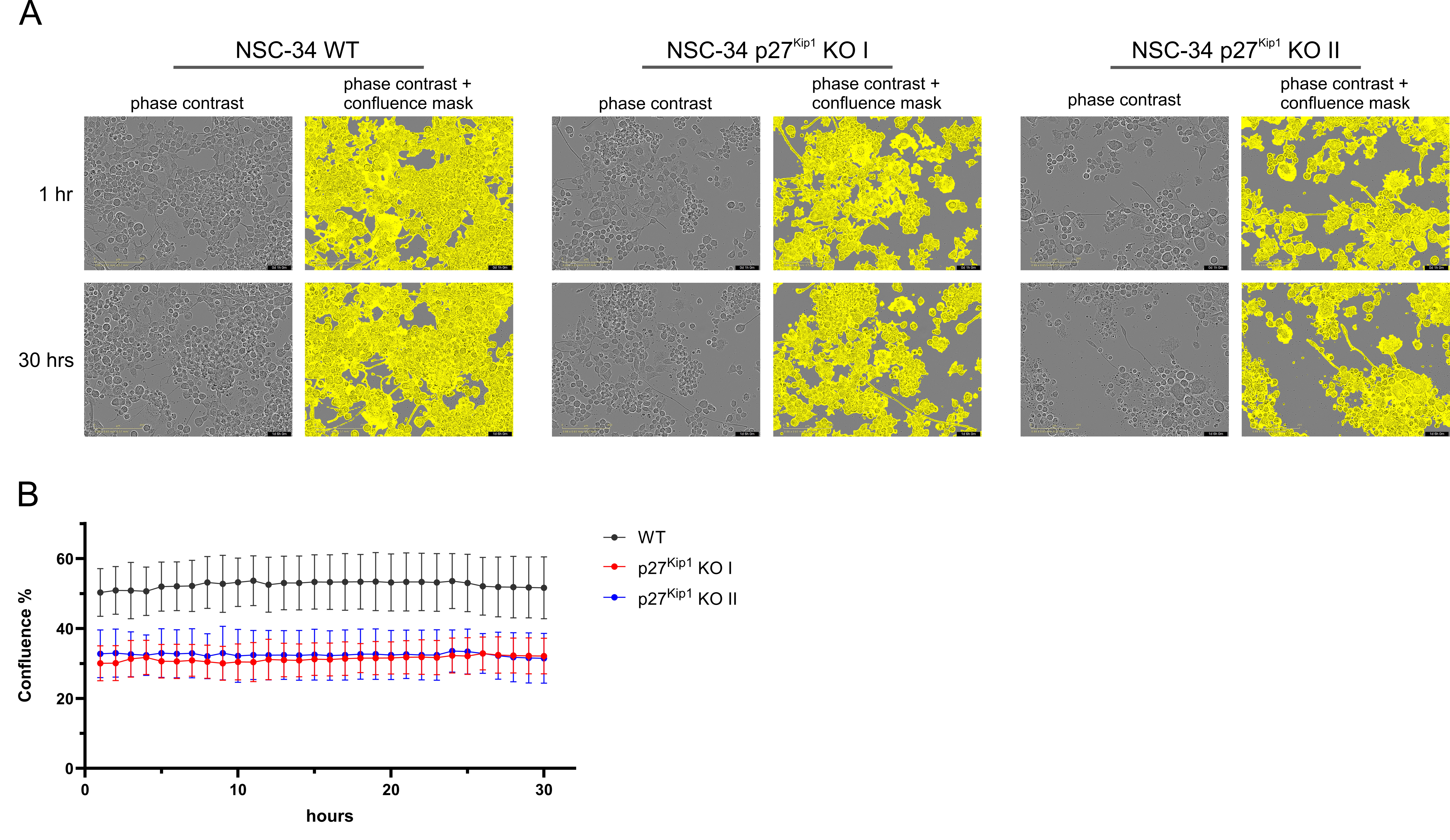
